# *DepVerdict*: using validation reports to guide model correction and refinement before deposition

**DOI:** 10.64898/2026.12.20.775647

**Authors:** Hiran Malinda Lamabadu Warnakulasuriya Patabendige, Alexander Dzierzanowski, Mohamad Buglisi

## Abstract

A Worldwide Protein Data Bank (wwPDB) validation report identifies sites that need inspection. *DepVerdict* uses the report to guide correction and refinement before deposition. A new side-chain conformation requires support in the local electron density, whereas most bond, angle and planarity corrections are judged on geometry. The program records each decision and retains every intermediate model. The software version and sampling rules were fixed before 300 previously refined, OneDep-validated X-ray structures were drawn from three groups. Among 294 evaluable structures, 168 had at least one listed polymer standard-geometry outlier at the start, and 103 of these had fewer after one round. Group totals fell by 24–42%. In the group selected for frequent outliers, the count fell from 1754 to 1024 across 97 structures (42%, 95% interval 32–52%). There, local density agreement changed less favorably at corrected than at untouched residues (median difference in the change of real-space correlation −0.014, 95% interval −0.019 to −0.009). Of 165 changed models, 155 could be compared on three validation measures. In 7 of them, *R*_free_ as recalculated by the wwPDB service rose beyond the study’s tolerance. Whole-model refinement brought 30 of 50 simulated early models 42–78% of the way back to the deposited coordinates. In a separate test, *DepVerdict* corrected 93 of 340 planted errors. The decision record lets a crystallographer inspect the evidence for each change before accepting it for deposition.

**Synopsis:** *DepVerdict* corrects and refines models flagged by Worldwide Protein Data Bank (wwPDB) validation, keeping each change only when *R*_free_, where measured, and the other monitored measures meet pre-specified thresholds. Across three groups drawn from 300 previously refined, OneDep-validated X-ray structures, total counts of polymer standard-geometry outliers fell by 24–42%.

## 1. Introduction

Programs for modeling and refining crystal structures have long reduced the need for manual refinement. Each X-ray structure undergoes Worldwide Protein Data Bank (wwPDB) validation as part of deposition (Gore *et al*., 2017). At this step, flags still arise. In our experience, resolving the last few validation flags can be the most time-consuming part of preparing a structure for deposition.

The validation report combines geometry checks, analysis of the diffraction data and measures of fit (Read *et al*., 2011; Gore *et al*., 2017). A flag need not be an error. It may mark a real, unusual feature that clear evidence supports (Gore *et al*., 2017). The report locates sites, but it leaves open whether the data support a change. *MolProbity* evaluates contacts and geometry (Chen *et al*., 2010; Williams *et al*., 2018). *Coot* (Emsley *et al*., 2010) supports rebuilding a chosen site. *PDB-REDO* combines whole-model re-refinement with local rebuilding: it rebuilds side chains, flips peptide planes and removes waters without density (Joosten *et al*., 2014). Its web server is meant for use before deposition.

*DepVerdict* starts from validation findings, tests proposed corrections against the model and its data, and records the evidence for keeping or declining each change (Fig. 1). Each correction is made on a copy. It is kept only when *R*_free_, where measured, and the validation measures the correction does not target stay within pre-specified thresholds. Every decision is recorded with its measurements, and all intermediate models are retained for inspection and recovery. Findings the program does not correct remain for manual review.

**Figure 1.**
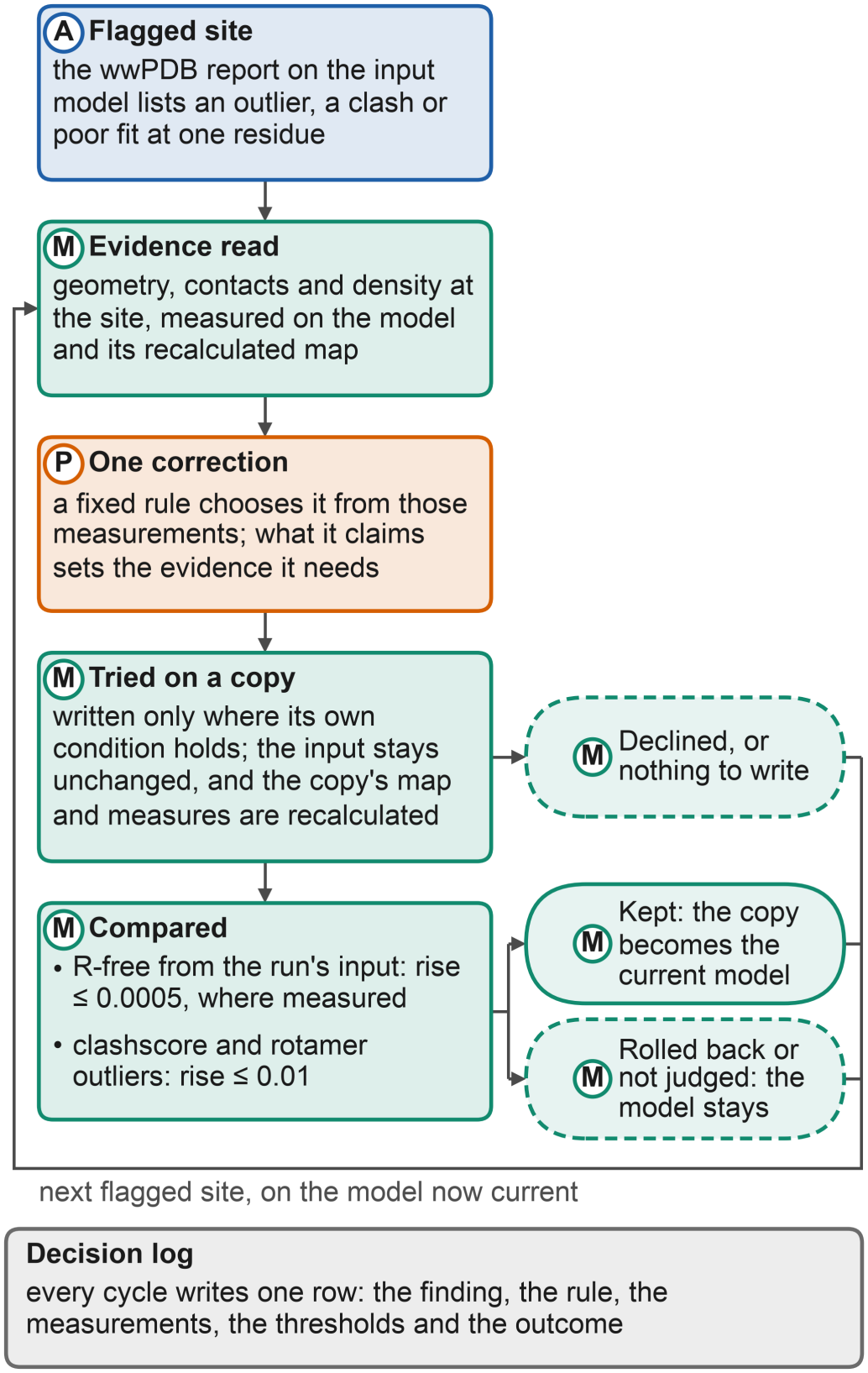
One cycle of *DepVerdict* at one flagged site. Each box carries a letter for who decides it: the archive’s validation service (A), a local measurement (M) or the program’s fixed rules (P). The flags come from the report on the input model. The correction chosen for the site is written to a copy only where its own condition holds, and is otherwise declined. The copy is then compared with the thresholds. *R*_free_ may rise from the run’s input by at most 0.0005, where it is measured. For most corrections, a rise of up to 0.01 is allowed in the clashscore and in the rotamer-outlier percentage. The outcome with a solid outline changes the model, and those with a dashed outline do not. Every cycle, kept, rolled back or declined, writes one row to the decision log. The next cycle takes the next flagged site on the model now current.

To measure the scope for further correction after refinement and deposition, we evaluated *DepVerdict* on 300 public X-ray structures that had already been validated through OneDep. Structures from our laboratory were used in development, and a separate set of public structures was used to build the general code. The test set excluded every development entry that a scan of the development records found.

## 2. How *DepVerdict* works

### 2.1. Overview

*DepVerdict* is a Python package that reads a deposition’s coordinates, reflections and validation report through *Gemmi* (Wojdyr, 2022). Version 1.0.5, evaluated here, starts from supplied coordinates and can perform both local corrections and whole-model refinement. The program has two parts (Fig. 2). The deposition checks inspect a package and write nothing. The correction engine edits a copy of the model, one correction at a time.

**Figure 2.**
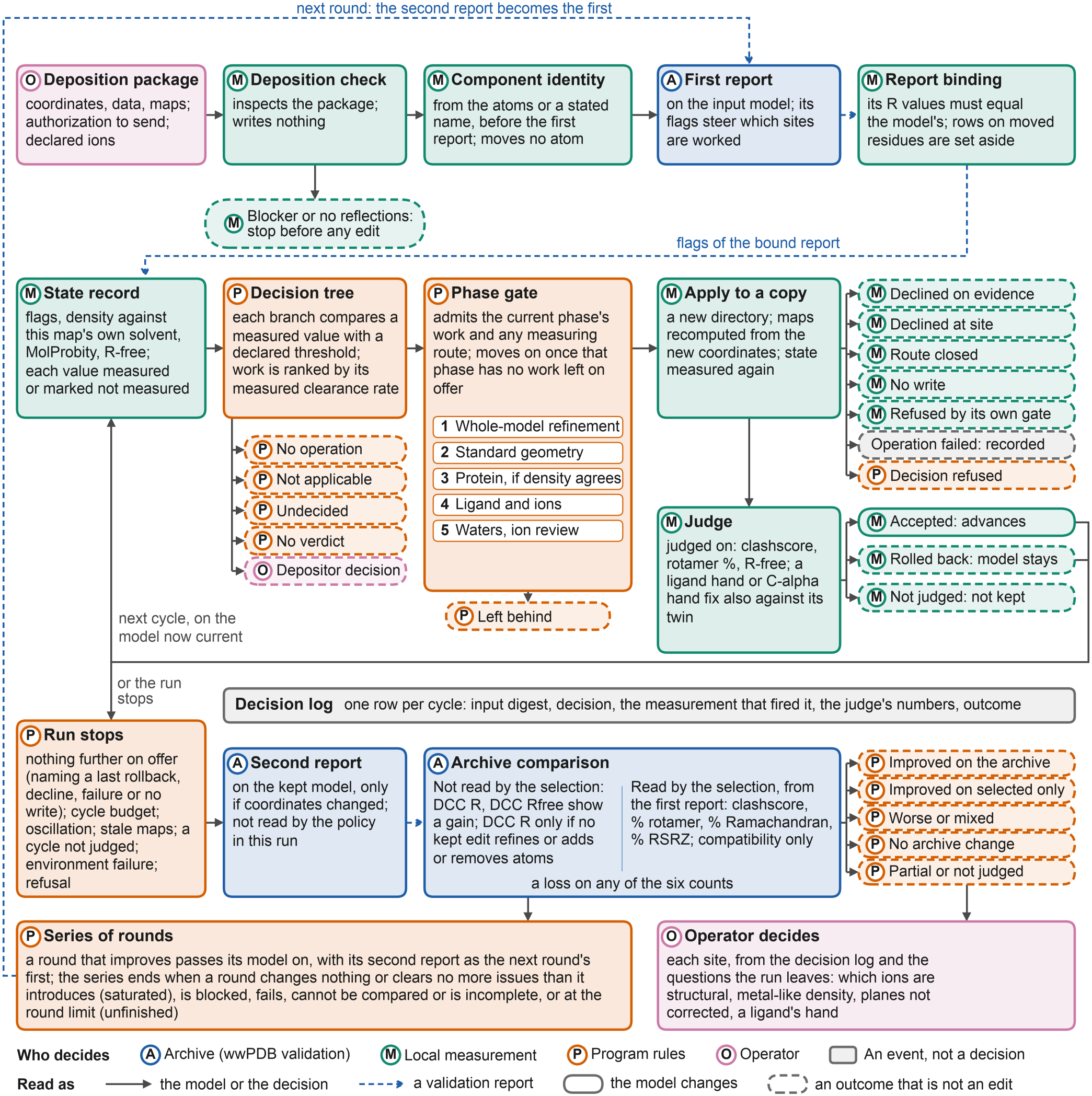
How *DepVerdict* works, from a deposition package to the decisions left to the operator. Each box carries a letter for who decides it: the archive’s validation service (A), a local measurement (M), the program’s fixed rules (P) or the operator (O). Solid arrows carry the model or a decision, and dashed arrows carry a validation report. Among the outcomes, one with a solid outline changes the model and one with a dashed outline does not. Fig. 1 follows one cycle. Runs can be chained into a series of rounds. The public test ran one round per entry.

A run follows a fixed sequence. The 40 checks, in 9 families, come first (Table 1). Absent structure factors, or any blocking finding other than atoms at zero occupancy, end the run before any edit. Intensities are converted once to amplitudes by the French and Wilson treatment (French & Wilson, 1978) in *ctruncate* (Agirre *et al*., 2023). Every component with at least 4 non-hydrogen atoms, other than water or a standard residue, is then identified against the Chemical Component Dictionary (Westbrook *et al*., 2015; Heller *et al*., 2015). The archive supplies a validation report on the input model, and its flags steer which sites are worked. The engine runs until nothing is left to propose or a stop rule applies. If the model changed, the service then reports on the kept model. Nothing that chooses a correction reads the second report.

### 2.2. Measuring a site and choosing a correction

Decisions are taken from one record per model. Each recorded value names the program that measured it, and a missing measurement is recorded with its reason, never as zero. Maps are recalculated by *REFMAC5* (Murshudov *et al*., 2011) for each new model.

The program’s rules are fixed and deterministic, with 39 branches, and Table S1 of the supporting information (SI) lists their 16 thresholds. Each branch stores the measurements it used, so every decision can be read back. Work proceeds in 5 phases in a fixed order: whole-model refinement, standard geometry, protein, ligands and ions, and solvent.

The program can propose 17 corrections, of which 13 write coordinates. They are grouped by what each claims about the model, because the claim decides which evidence must support it (Table 1). A proposed side-chain conformation or new water site must have local density support. A correction that restores a bond length or angle must improve every targeted restraint and meet the local geometry and contact criteria of Section 2.3. When a correction cannot proceed, the program records whether the reason blocks further corrections at that site, of that kind, of every kind that reads the map, or for the whole run.

**Table 1.** What *DepVerdict* checks and corrects. Corrections are grouped by the claim each makes. Density is 2*mF*_o_ − *DF*_c_ unless stated. Each kept change must meet the criteria for that correction. These include the thresholds on clashscore, rotamer outliers and, where measured, *R*_free_. Toward a declared component, rotamer outliers do not decide and the clashscore has a limit of its own.

| **Claim (number of corrections): corrections** | **What must hold before writing** |
|---|---|
| Deposition checks (40): coordinates against the reflections, the Chemical Component Dictionary, the monomer library (Vagin *et al.*, 2004) and the written account | Nothing is written. A check that lacks an input is listed as not run, never as passed |
| Better overall fit (1): whole-model refinement | *R*<sub>free</sub> measured, the displacement model reproducible and every declared link bonded |
| Measured value at its target (3): bond, angle or plane to its library ideal; plane projection; refinement under report targets | Bond or angle: geometry-weighted refinement of a zone of up to two residues either side. Plane: the atoms of the group moved onto their best-fit plane, main chain held |
| Atoms belong elsewhere (5): regularization; torsion search; contact-driven refit; library rotamer; water placement | Regularization and library rotamer: moved atoms at 1.2σ or above, none losing more than 0.3σ. Torsion search: a gain of 0.3σ at the least ordered side-chain atom. Water placement: only in an under-watered model |
| Atoms the data do not support (2): solvent removal; side-chain truncation | Flagged water or additive: the vacated site empty. Undeclared ion: below −3.0σ in *mF*<sub>o</sub> − *DF*<sub>c</sub>. Truncation: referred to the user |
| Model agrees with its declared component (2): ligand stereocenters; residue Cα | The declared hand at every center, judged against a paired twin refined without the correction |
| Measure or propose only (4) | Nothing is written |

### 2.3. Keeping or refusing a change

Each cycle applies one correction to a fresh copy and measures the result. *R*_free_ comes from the package’s own zero-cycle *REFMAC5* run. Relative to the run’s input, it may rise by at most 0.0005 by default. Where *R*_free_ is measured, this model-selection threshold decides every kept change and stops a drift built from small steps. In 2 of 300 public entries, and in 1 early model derived from an affected entry, release 1.0.5 judged proposed changes on the wrong free reflections. The deposited test set used a flag value *REFMAC5* does not read as free. The wwPDB comparisons used the deposited free sets. In 11 of 300 public entries, 32 kept changes had no measured *R*_free_ and were held to the other thresholds. The SI gives the reason each run recorded. Relative to the cycle’s input, and again relative to the run’s input, the free set is resampled 10000 times for both models together. A rise beyond half the 95% interval width of the difference rejects the cycle. For a standard-geometry correction, these two comparisons are recorded but do not decide. Where resampling cannot reproduce the program’s *R*_free_, their threshold is 0.002. For most corrections, neither the *MolProbity* clashscore nor the percentage of rotamer outliers (Chen *et al*., 2010) may rise by more than 0.01. A cycle whose clashscore or rotamer outliers were not measured is not kept. Table S5 gives each rule on *R*_free_, its purpose and value, and which one decides.

A cycle near the default threshold can be kept in one run and rolled back in another, in repeats with identical code and input (SI). In the public release, this threshold is a user setting, `--r-free-max-rise`, from 0 to 0.002, with the same default.

A standard bond or angle outlier is corrected by geometry-weighted real-space refinement of its zone in *Coot* (Emsley *et al*., 2010). The zone correction is kept only if every targeted restraint improves and no other restraint of the zone becomes an outlier. No more than two contacts at the moved atoms may be new or deeper.

### 2.4. Whole-model refinement, including early-stage models

Whole-model refinement runs *REFMAC5* at half the X-ray weight that its automatic weighting reaches on the same model. The side-chain targets of the standard amino acids come from the geostd library (Engh & Huber, 2006), which the wwPDB report judges by. The default monomer library of the Collaborative Computational Project No. 4 (*CCP*4; Agirre *et al*., 2023) carries different targets or wider standard deviations for some of these bonds and angles, so a refinement restrained to it can move side chains onto targets the report then lists as outliers. A refinement is kept only if neither the rotamer-outlier percentage nor the clashscore rises by more than 0.01, the total of validation outliers and the count of standard-geometry outliers do not rise, and *R*_free_ meets the rules of Table S5. The same route refines an early-stage model that has not yet converged. Any write that loses a ligand or ion, moves an atom at zero occupancy, or deletes a component its decision did not name is undone.

### 2.5. Solvent

Adding a water can lower *R*_free_ even where the site holds no water, so waters are judged by their density and contacts, not by the fit. A model whose ordered solvent matches its resolution receives no water, and candidate sites are listed for the user. A clearly under-watered model, such as an early model, receives waters under strict map rules. Each needs a difference-density peak and a hydrogen-bonding partner, creates no new clash and must keep its density in the map recalculated with it. A flagged water or crystallization additive is removed only where every vacated site is empty in the map recalculated without it. A component declared as the subject of the study is never removed.

### 2.6. The record and what is left to the user

Each cycle writes one row to a decision log (Fig. 1), which also names the moved atoms and the input and output models. Inputs are identified by SHA-256 digest and never overwritten. All intermediate models are retained for inspection and recovery, so any change can be reversed by naming the model before it. A refusal is recorded as fully as a change, with the measurement that blocked it. The run ends with the questions it leaves for the user, such as which modeled ions are structural. Atoms at zero occupancy are reported and held in place, and whether to remove or model them is the user’s decision. Table S8 shows two cycles of one public entry’s log, one kept and one rolled back.

The wwPDB validation service (Gore *et al*., 2012, 2017), queried with the *Phenix* client `phenix.get_pdb_validation_report` (Liebschner *et al*., 2019), assesses the input model and, if it changed, the kept model. Of its 6 metrics compared, 4 are the outlier measures corrections are chosen from: the clashscore and the outlier percentages for rotamers, Ramachandran angles and the real-space R-value Z-score (RSRZ). A gain in fit rests on the *R*_free_ the service recalculates for the final model (Brünger, 1992), which its reports label DCC *R*_free_, after the wwPDB program that computes it. No correction is chosen from it. Where the program read the deposited free set, the same reflections also informed model selection. DCC *R*_free_ is therefore an external cross-check, not a blind test. To compare two wwPDB reports, the study counts a change past 0.1 in an outlier measure, or at a single outlier or clash where that is smaller, and past 0.002 in an *R* value. These are *DepVerdict*’s declared tolerances, not wwPDB values (Table S5).

### 2.7. Running the program

`depverdict in.cif --sf in.mtz` runs the deposition checks. The option `--end-to-end` runs the whole chain: the checks, a report on the input model, the correction loop and a report on the kept model. The model and data leave the machine only for the wwPDB validation service, and only with the explicit flag `--i-am-sending-this-to-wwpdb`. Without it, `--what-would-be-sent` prints the file list and opens no connection.

On the test set, a run took a median of 11.3 min of wall-clock time, including its requests to the wwPDB service, and its correction cycles a median of 3.2 min (SI).

*DepVerdict* runs from the command line. An optional interface lets an artificial intelligence assistant invoke the same operations and read the decision record. The program applies the same rules in both settings.

## 3. Generalization to public structures

### 3.1. The test set

Version 1.0.5 and the sampling rules were fixed before 300 public X-ray entries were drawn from the Protein Data Bank (PDB; wwPDB consortium, 2019). Eligible entries were released from 2023-01-01 to 2026-10-31. Each has deposited structure factors, one model, a protein polymer, at most 15000 atoms, a stated *R*_free_ and a public validation report. Every development entry that the scan of the development records found was excluded. The deposited coordinates and their wwPDB validation report provided the starting point for each comparison.

Each eligible entry falls in one of three groups, and 100 were drawn from each. Entries with frequent geometry outliers list at least 5 polymer standard-geometry outliers (bond, angle, chirality or planarity) in their own wwPDB report. Entries with lower resolution or unfavorable metrics list fewer. They have a resolution worse than 3.0 Å, or a deposited *R*_free_ or archive clashscore in the worst decile of their resolution bin. The remaining eligible entries are neither. Equal sampling from the three groups tests performance across these conditions. An archive-wide rate would need a different weighting. Each entry ran one round of the released program, unchanged, on the archive’s files as deposited. Groups were assigned from the archived wwPDB reports, and the runs used reports regenerated at run time. In the runs’ own reports, 2 entries of the other two groups list at least 5 outliers (SI). The SI gives the draw and the outcome of every run (Table S2).

The primary measure is *F*, the fraction of listed polymer standard-geometry outliers removed, net of any introduced, with a bootstrap 95% interval. An outlier on a deleted residue, atom or conformer counts as remaining, so a deletion never reads as a correction. A changed model counts as harmed when a wwPDB report finds its clashscore, rotamer-outlier percentage or DCC *R*_free_ worse than the input’s beyond the study’s thresholds. The fit check compares the change in per-residue real-space correlation coefficient (RSCC) at corrected residues with that at untouched residues of the same entry.

### 3.2. Results

Among 97 evaluable, previously deposited structures selected for frequent geometry outliers, the total fell from 1754 to 1024, a 42% reduction (Fig. 3; Table 2). *F*, the fraction removed, was 0.416, with a 95% interval of 0.324 to 0.518. *F* was 0.324 in the remaining eligible entries and 0.242 in the group with lower resolution or unfavorable metrics. In the frequent-outlier group, angle outliers fell from 1158 to 673, bond outliers from 377 to 230, and planarity outliers from 217 to 119. Fig. 3(*d*) gives the counts by kind, pooled over the three groups. Entries of this group listing no outlier rose from 0 to 13 of 97. No entry in any group went from no outlier to some. Fig. 3 shows how the effect varies among structures, including entries with no outlier at the start.

**Figure 3.**
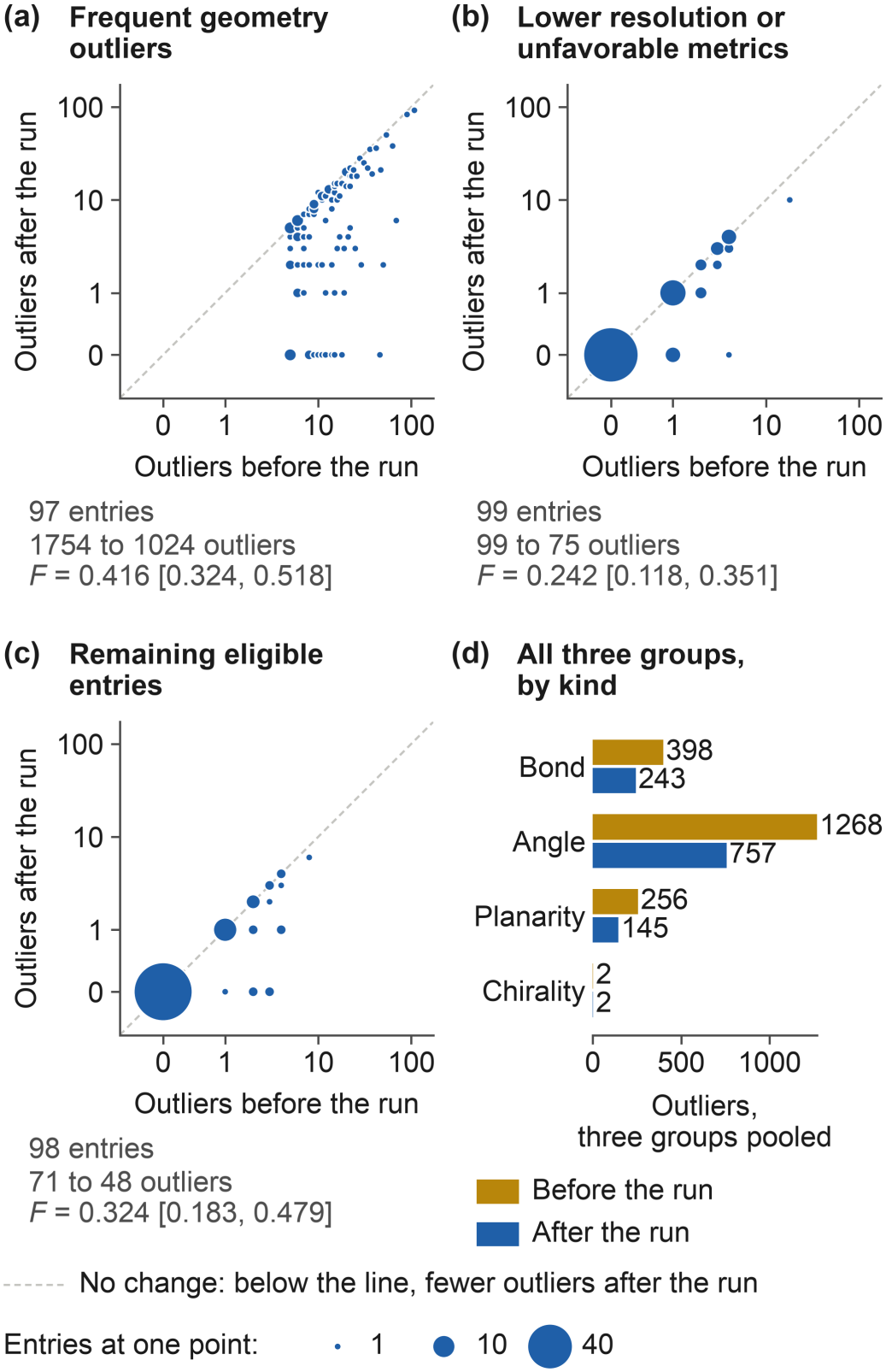
Polymer standard-geometry outliers listed by the wwPDB report before and after the run, in the three groups of the public set. (*a*) Frequent geometry outliers, (*b*) lower resolution or unfavorable metrics and (*c*) the remaining eligible entries. Groups were assigned from the archived wwPDB reports. In the runs’ own reports, 2 entries of (*b*) and (*c*) list at least 5 outliers at the start. In (*a*) to (*c*), each mark is an entry that the primary measure counts. The dashed line marks no change, so a mark below it is an entry with fewer outliers after the run. Coincident entries are not jittered: the area of a mark is proportional to the number of entries at that point. The axes of (*a*) to (*c*) are linear below one outlier and logarithmic above it. Each of these panels gives the entries counted, the outliers summed before and after, and *F*, the fraction removed, with its bootstrap 95% interval. (*d*) The same outliers of all three groups, pooled by kind, on a linear axis. In each pair, the upper bar is the count before the run and the lower bar the count after it.

Per structure, outliers fell in 103 of the 294 counted entries, stayed the same in 190 and rose in 1. Of the 168 entries listing an outlier at the start, 103 improved and 24 reached none. In the frequent-outlier group, 77 of 97 improved, 13 reached none and the median entry lost 5 outliers. This group gave 730 of the 777 outliers removed, net, across the three groups (94%).

In 34 entries of the frequent-outlier group, a refinement was kept. This subgroup is defined by that outcome, so it describes where refinement was accepted, not its effect on an entry drawn at random. In it, *F* was 0.877 (0.810–0.928), and DCC *R*_free_ changed by a median −0.0007 over 32 compared entries. In 25 of them the kept refinement was of the whole model. In the other 9 it refined the flagged residues and their neighbors under the report’s targets. These entries accounted for 521 of the 730 net outliers removed in the group. In the 45 counted entries that kept local corrections without a refinement or a solvent change, *F* was 0.212 (0.159–0.279). Across the group, 416 of the 1024 outliers that remained were backbone or peptide-link outliers of kinds with no targeted correction. In the 34 entries that kept a refinement, outliers of all kinds without a targeted correction fell from 177 to 25.

The wwPDB reports allowed all three monitored measures to be compared for 155 of the 165 changed models. Of these, 148 stayed within the study’s thresholds, and 7 exceeded the threshold of 0.002 for a rise in DCC *R*_free_ (Table S6). For the clashscore and rotamer outliers, the counts were 0 and 0 (Table S7). Counting the 10 changed models the reports could not compare as harmed gives a worst case of 17 of 165. The median change in DCC *R*_free_ was within 0.002 in each group. In the frequent-outlier group, per-residue RSCC changed less favorably at corrected residues than at untouched residues of the same entry. The median difference was −0.014 across 46 entries, with a 95% interval of −0.019 to −0.009. That interval spans the pre-specified margin of −0.010.

Descriptively, over the 65 entries of the three groups with a fit comparison, RSCC fell at 206 of 233 corrected residues (88%). At the 38413 untouched residues, it fell at 32% and rose at 26%. The median change was −0.014 at corrected residues and 0.000 at untouched ones. The largest losses were −0.161, −0.138 and −0.133. Losses greater than 0.05 occurred at 36 corrected and 2 untouched residues. The SI gives which changed models allow the comparison.

**Table 2.**
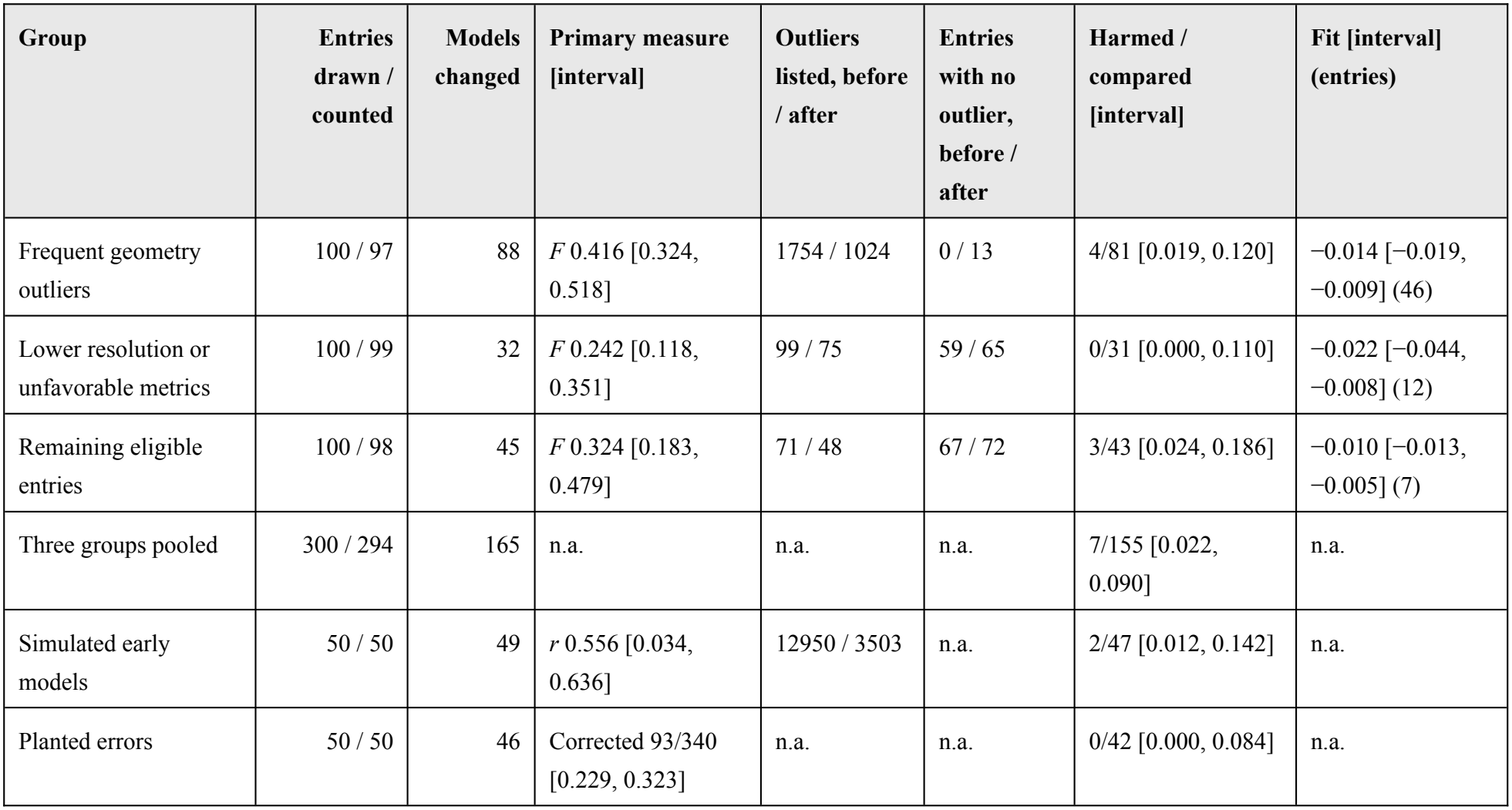
Results on the public set and on the two recovery tests. For the three groups the primary measure is *F*, the fraction of listed polymer standard-geometry outliers removed. For the early models it is the median recovery *r*, and for the planted errors the number corrected. Early-model outliers are counted over the 48 models that *F* counts. A harmed model is a changed model that a wwPDB report finds worse than the input beyond the study’s thresholds on clashscore, rotamer outliers or DCC *R*_free_ (the *R*_free_ as the wwPDB service recalculates it). Its denominator is the changed models the reports could compare. Fit is the median within-entry difference in RSCC change, corrected minus untouched residues. Intervals are 95%: bootstrap for *F*, *r* and fit, Wilson for counts. Table S3 gives the class each registered rule assigns. n.a., not measured for that group.

| **Group** | **Entries drawn / counted** | **Models changed** | **Primary measure [interval]** | **Outliers listed, before / after** | **Entries with no outlier, before / after** | **Harmed / compared [interval]** | **Fit [interval] (entries)** |
|---|---|---|---|---|---|---|---|
| Frequent geometry outliers | 100 / 97 | 88 | *F* 0.416 [0.324, 0.518] | 1754 / 1024 | 0 / 13 | 4/81 [0.019, 0.120] | −0.014 [−0.019, −0.009] (46) |
| Lower resolution or unfavorable metrics | 100 / 99 | 32 | *F* 0.242 [0.118, 0.351] | 99 / 75 | 59 / 65 | 0/31 [0.000, 0.110] | −0.022 [−0.044, −0.008] (12) |
| Remaining eligible entries | 100 / 98 | 45 | *F* 0.324 [0.183, 0.479] | 71 / 48 | 67 / 72 | 3/43 [0.024, 0.186] | −0.010 [−0.013, −0.005] (7) |
| Three groups pooled | 300 / 294 | 165 | n.a. | n.a. | n.a. | 7/155 [0.022, 0.090] | n.a. |
| Simulated early models | 50 / 50 | 49 | *r* 0.556 [0.034, 0.636] | 12950 / 3503 | n.a. | 2/47 [0.012, 0.142] | n.a. |
| Planted errors | 50 / 50 | 46 | Corrected 93/340 [0.229, 0.323] | n.a. | n.a. | 0/42 [0.000, 0.084] | n.a. |

Fig. 4 shows two sites selected by a fixed rule. The first is a planarity correction in 9H8W (Freitag-Pohl & Pohl, 2026), the second an angle correction in 9VSJ (Chelykhova *et al*., 2026). At the second site the local fit improved, although the structure’s total number of listed geometry outliers rose from 10 to 12.

**Figure 4.**
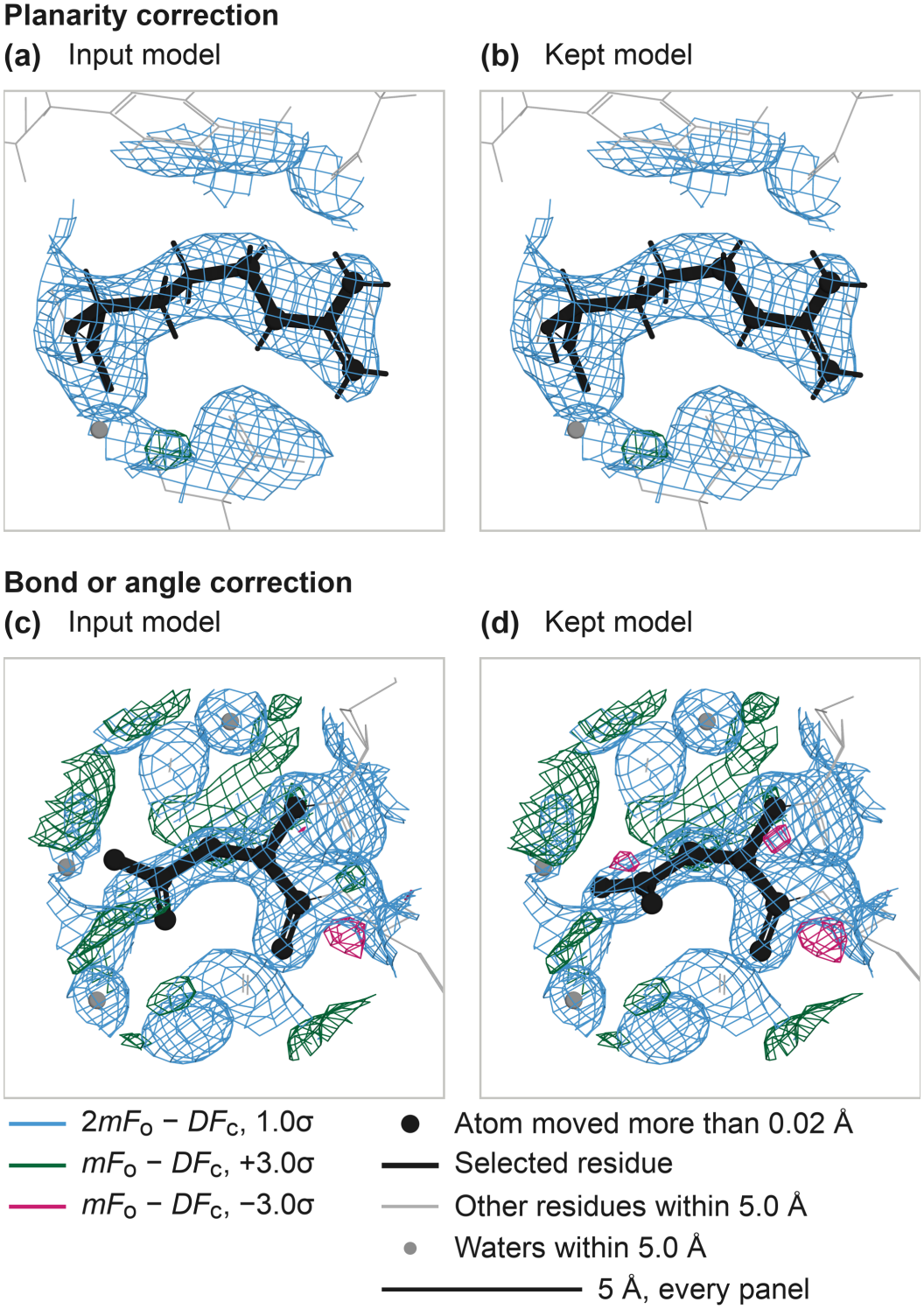
Corrected residues of the public set, from the decision log into the density. Each site was chosen by a fixed rule, not by appearance, applied once per kind of correction. The rule takes the first entry of the frequent-outlier group in draw order whose fit check applies and in which a kept correction of that kind names a corrected residue. In it, the rule takes the first such residue in the input model’s order. (*a*, *b*) A planarity correction: Arg 29 of chain A in entry 9H8W (Freitag-Pohl & Pohl, 2026). Its side-chain atoms were moved onto their best-fit plane, by up to 0.13 Å. Its RSCC was 0.922 before the run and 0.920 after it. (*c*, *d*) A bond or angle correction: Asp 305 of chain A in entry 9VSJ (Chelykhova *et al*., 2026), corrected by geometry-weighted refinement of its zone. Its non-hydrogen atoms moved by up to 0.86 Å, and its RSCC was 0.753 before and 0.792 after. Its local fit improved, yet this entry was the only one of the 294 structures counted whose standard-geometry outliers rose in total, from 10 to 12. Both the site and the final report need inspection. The rule selects no site for a side-chain conformation change or a whole-model refinement. (*a*, *c*) The model the run started from. (*b*, *d*) The model it kept. Spheres mark the residue’s non-hydrogen atoms that moved by more than 0.02 Å between the two models. Each panel shows 2*mF*_o_ − *DF*_c_ at 1.0σ and *mF*_o_ − *DF*_c_ at ±3.0σ from the run’s own zero-cycle *REFMAC5* on that model. In each row, atoms and mesh lie within 5.0 Å of one point and within ±3.0 Å of it along the viewing direction, in one view. Scale bar, 5 Å.

## 4. Recovery of perturbed models and planted errors

Two tests measured recovery of deliberately introduced changes, with the deposited coordinates as the reference. Their entries were taken in draw order from the frequent-outlier group and the remaining eligible entries. Early models were made from deposited models by removing waters, additives, hydrogens and translation/libration/screw (TLS) parameters, setting one *B* factor for all atoms, and displacing every atom by a smooth field of 0.400 Å root-mean-square size. Each run used the deposited data. In the second test, the side-chain changes were histidine ring flips, asparagine or glutamine amide flips, and rotations of 60° or 120°. They were introduced at well-ordered residues without a flag in the starting report. One water was also placed in empty solvent in each model.

Across 50 simulated early models, the median polymer heavy-atom root-mean-square deviation (RMSD) from the deposited coordinates fell from 0.400 to 0.178 Å (Fig. 5; Table 2). Of these models, 30 recovered 42–78% of their initial displacement, and all 30 kept a whole-model refinement [Fig. 6(*a*, *b*)]. Among the 48 models evaluated for standard geometry, the total number of outliers fell from 12950 to 3503 (73%). Across 47 models with comparable DCC *R*_free_ values, the median share of the gap to the deposited value that was closed was 69.6%. Of 49 changed models, 47 could be compared on all three monitored measures, and 45 met the study’s thresholds. The runs placed 2811 waters, against 14598 in the deposited models. Of the placed waters, 2526 had a deposited water within 0.5 Å over symmetry images (precision 0.899), and 2535 deposited waters had a placed one (recall 0.174). The matching is not one to one.

**Figure 5.**
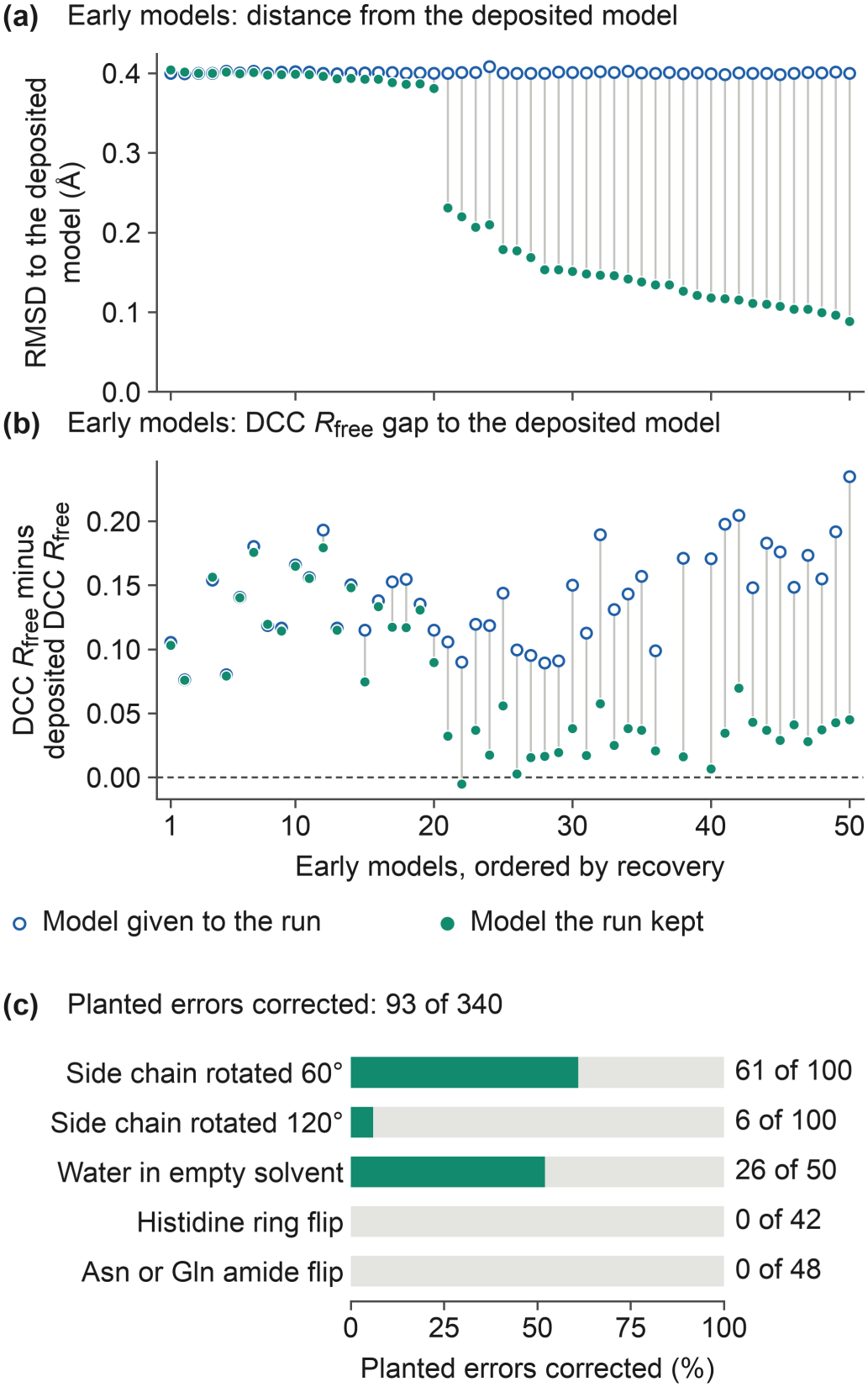
Recovery of deliberately introduced changes. (*a*) RMSD of the polymer heavy atoms from the deposited model, and (*b*) DCC *R*_free_ (the *R*_free_ as the wwPDB service recalculates it) minus the deposited model’s DCC *R*_free_, for each simulated early model. Open circles are the model given to the run and filled circles the model it kept. Models are ordered by their recovery, in the same order in both panels. Panel (*b*) shows the models with all three *R*_free_ values. (*c*) Number of planted errors corrected and total number introduced in each of the five kinds.

**Figure 6.**
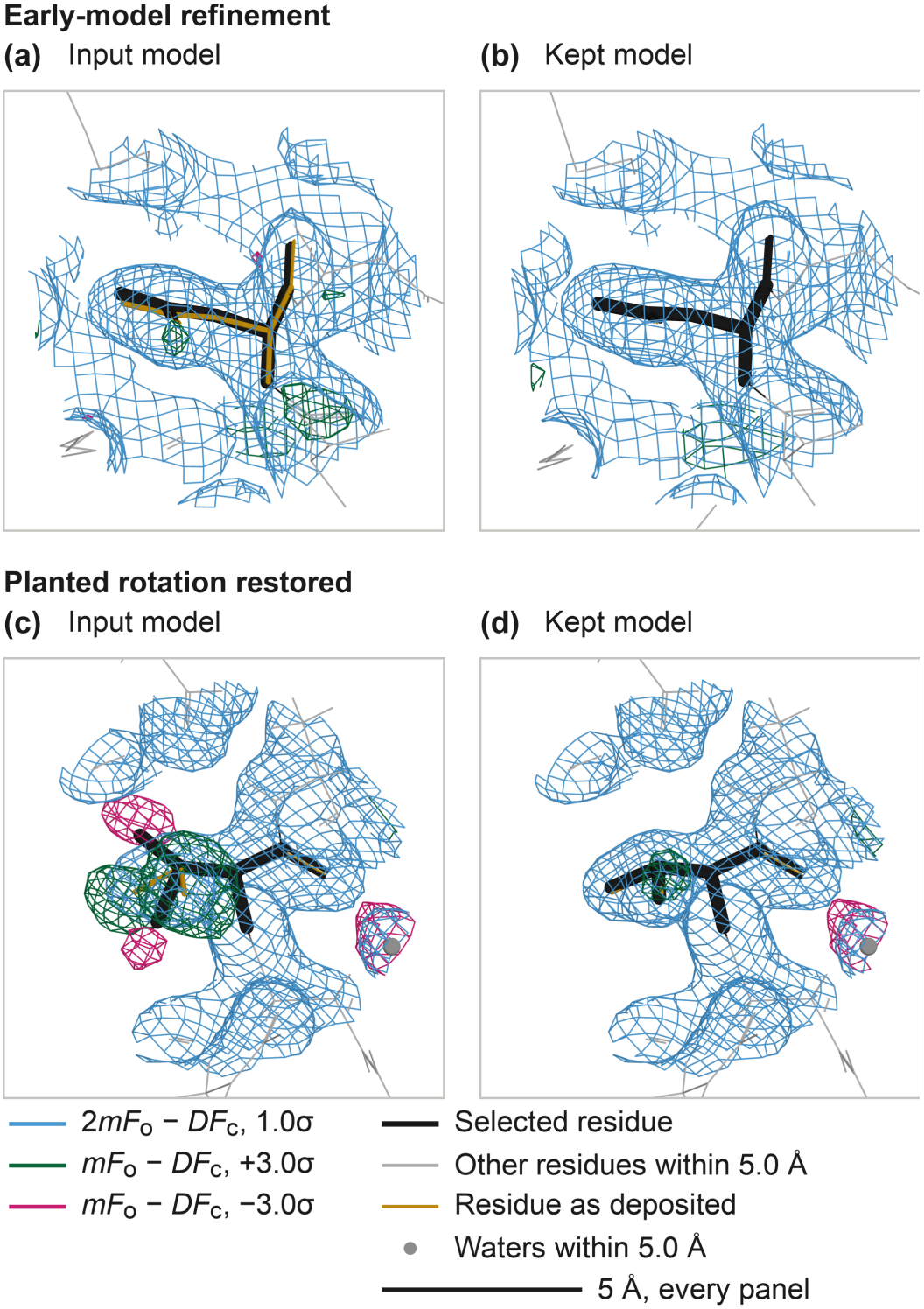
One site from each recovery test, chosen by a fixed rule before any image was drawn. (*a*, *b*) An early model: Asn 254 of chain C in entry 9QYP (Walla *et al*., 2025). Among the 30 recovered models, this model has the median recovery, 0.665, and this residue the median displacement from the deposited model. Where two values are central, the earlier model in queue order and the earlier residue in the model are taken. The residue was moved by a whole-model refinement, and its non-hydrogen RMSD from the deposited positions fell from 0.36 to 0.07 Å. (*c*, *d*) A planted 60° side-chain rotation: Val 547 of chain A in entry 9HWX (Lin *et al*., 2025), the first such rotation corrected in queue order. It was moved by a library-rotamer correction. Its rotated atoms lay up to 1.4 Å from their deposited positions before the run and up to 0.13 Å after it. (*a*, *c*) The model given to the run. (*b*, *d*) The model it kept. Thin sticks show the residue as deposited. Maps and display are as in Fig. 4, within 5.0 Å of one point and ±3.0 Å of it along the viewing direction. Scale bar, 5 Å.

*DepVerdict* corrected 93 of 340 errors planted in 50 models [Fig. 5(*c*)]. It restored 61 of 100 side chains rotated by 60° [Fig. 6(*c*, *d*)] and 6 of 100 rotated by 120°. It also corrected 26 of 50 waters added in empty solvent, leaving no water within 1.0 Å of the planted site. In 18 of these the water was gone, and in 8 one remained 1.01 to 2.11 Å away. No planted flip was corrected: 0 of 42 histidine ring flips and 0 of 48 asparagine or glutamine amide flips. The validation reports flagged 68 of the 90 residues carrying planted flips. A flag anywhere on the residue counted: a clash, a standard-geometry outlier, a rotamer outlier or an RSRZ outlier. No run proposed a flip or listed one for manual review. At 15 amide flips, a kept bond-length correction left the flipped orientation in place. Of the 40 planted errors at sites the report on the perturbed model did not flag, 4 were corrected. Of 46 changed models, 42 could be compared on all three monitored measures, and 42 met the study’s thresholds.

## 5. Discussion

A fall in listed outliers means that more sites pass the archive’s checks. One round removed 24–42% of the listed polymer standard-geometry outliers of deposited structures, as the archive’s own service counts them. Accuracy was measured directly only in the two recovery tests, where the deposited model is the reference. There, whole-model refinement brought 30 of 50 simulated early models 42–78% of the way back.

*DepVerdict* refines with the validation report as its guide, toward a model ready for deposition. In a follow-up control on structures selected for frequent outliers, it removed 44% of the geometry outliers by a local count, compared with 9% for *REFMAC5* at its automatic weight and with *CCP*4’s library (Table S9). Of the 55 models whose displacement parameters both could keep, *REFMAC5* left 35 worse than the input on the clashscore, rotamer outliers or *R*_free_, and *DepVerdict*, whose rules use these measures, 1. On the simulated early models, the median recovery of the imposed displacement was 62% with *REFMAC5* alone and 56% with *DepVerdict*.

Corrected residues changed their density agreement less favorably than untouched residues. RSCC fell at 206 of 233 corrected residues, with a median change of −0.014, while untouched residues of the same entries changed by a median of 0.000. In the frequent-outlier group, the median contrast lies past the pre-specified margin of −0.010, and its 95% interval spans that margin. The planarity and the bond or angle corrections do not require local density agreement to improve. A planar group is moved onto the plane that best fits its atoms, and a bond or angle zone is refined with geometry weighted over the map. These data cannot show whether a deposited deviation was an error or a real feature that the density supports.

The largest reduction in listed geometry outliers occurred in the frequent-outlier group. It gave 730 of the 777 outliers removed, net, and 77 of its 97 counted entries improved. Most of that reduction came from entries that kept a refinement. The reduction was smaller in entries that retained local corrections alone. Among the planted errors, most rotations of 60° were corrected, but few of 120° and no flips [Fig. 5(*c*)].

A crystallographer should question a kept correction where local fit falls sharply, where the deposited geometry may be real, or where the service’s *R*_free_ disagrees with the program’s (Table S6). The largest single loss in RSCC was −0.161. At 15 planted amide flips, a kept bond-length correction left the wrong orientation in place. A correction can meet its own criteria while a larger error remains at the site. In 12 of the 20 early models that kept no refinement, the first refinement was rolled back only because rotamer outliers rose. The decision log names each site with its measurements, and every intermediate model can be restored.

*DepVerdict* complements refinement, model-building and validation programs rather than replacing them. It runs *REFMAC5*, *Coot* and *MolProbity*, takes its targets from the wwPDB report, and records why each change was kept or refused. That record lets a depositor check each correction, and reverse any of them, before deposition.

## 6. Future improvements

User input is still required, especially in the hard cases: poorly refined models and early-stage models. Release 1.0.5 corrected no planted histidine ring flip or asparagine or glutamine amide flip. These orientations require manual inspection of the report and model. The crystallographer also judges unusual conformations, weak density and uncertain ligand identities. Planned improvements include automatic correction of these flips, better recovery of larger side-chain rotations and targeted correction of backbone outliers. They also include a criterion that weighs rotamer changes against fit and an *R*_free_ threshold set from measured run-to-run variation.

## Code availability

*DepVerdict* is written in Python and distributed from https://github.com/Hiran001/depverdict, public from journal submission, where it is installed and run as `depverdict`. All registered benchmark results were obtained with release 1.0.5, tagged `v1.0.5` at commit 7714b0d, which runs on Linux. The public release, 1.1.0, includes corrections made after the test. They cover the two limitations of release 1.0.5 that the SI describes, for the free-set flag and the TLS restart. The public release also refuses a run whose validation report names a different residue from the input model. Both releases will be archived on Zenodo on publication. *DepVerdict* is distributed under the PolyForm Noncommercial License 1.0.0. It permits use, modification and sharing without charge for academic research and other noncommercial purposes. Commercial use needs a license agreed separately with the author, as the repository’s `COMMERCIAL.md` states. Defect reports and feature requests go through the repository’s issue tracker. The program drives external programs installed separately under their own licenses. These include *REFMAC5* (Murshudov *et al*., 2011) and other *CCP*4 programs (Agirre *et al*., 2023), *MolProbity* (Chen *et al*., 2010; Williams *et al*., 2018), *Phenix* (Liebschner *et al*., 2019) and *Coot* (Emsley *et al*., 2010). It reads and writes crystallographic files through *Gemmi* (Wojdyr, 2022).

## Data availability

The tests use released PDB entries and their public wwPDB validation reports only. A data deposit on Zenodo, made on publication, will cover the public set and both tests. It will hold the wwPDB validation reports the service returned on the input models and, where a run changed the model, on the kept models. It will also hold the final models and the per-entry results (Table S4). The SI names the analysis outputs and the scripts that select, run and analyze the entries, with their digests. The outputs and the analysis scripts will be archived with the deposit. The per-entry results and the analysis scripts are supplied to referees with the submission. The sealed registration, which holds the selection rules, and the decision records of every run are available to referees on request. The SI also gives the number of entries excluded as development data and the SHA-256 of their list.

## Acknowledgements

The authors thank Dr Yu Chen and the current members of the Chen laboratory, University of South Florida, for crystallographic data used in developing *DepVerdict*. We thank in particular Patrick Consol, Martyna Griciunaite and Dr Lian Jacobs.

## Author contributions

Lamabadu Warnakulasuriya Patabendige Hiran Malinda: conceptualization, methodology, software, validation, formal analysis, investigation, data curation, resources, visualization, project administration, writing, review and editing. Alexander Dzierzanowski: validation, as beta tester of the software, and writing (review and editing). Mohamad Buglisi: validation, as beta tester of the software, and writing (review and editing).

## Use of artificial intelligence tools

The first author designed the architecture, methods and acceptance criteria of *DepVerdict*. Its source code was written with a large language model (Claude, Anthropic) as programming assistant, under his direction. He reviewed the code, validated its behavior through the regression test suites and the benchmarks and measurements reported here, and is responsible for the software. The first author wrote the manuscript together with the same tool, which drafted sections, edited his text and checked the numbers and citations against their sources. The numbers are generated by scripts from the recorded results. The first author reviewed the manuscript and is responsible for its content.

## Related literature

The PDB entries named in the supporting information are cited as follows: 8J3A (Zhou *et al*., 2024), 9HUN (Karampa *et al*., 2026), 7GYL (Rodrigues *et al*., 2024), 8PWW (Wang *et al*., 2024), 10OT (Hodges *et al*., 2026), 8CD9 (Spiwoková *et al*., 2024), 9GDV (McCoull *et al*., 2025), 9GIO (Lucas *et al*., 2025), 9MRP (Lamer *et al*., 2025), 9ND5 (Primi *et al*., 2026), 8JVF (Kita *et al*., 2024), 9CLE (Abdoli *et al*., 2025), 9MW2 (Green *et al*., 2025), 9VSJ (Chelykhova *et al*., 2026), 7Z9B (Nadal *et al*., 2023), 8B4T (Breuer *et al*., 2025), 8OTO (Kremling *et al*., 2024) and 9R1I (Georgakopoulos *et al*., 2025). Entries 9P06 (Goldberg, 2026), 9X8B (Dong, 2026) and 9H8W (Freitag-Pohl & Pohl, 2026) have no primary publication recorded in the PDB. They are cited as data sets. Entry 7GPW (Lithgo *et al*., 2023) is cited as a data set, because the publication the PDB records for it describes a different structure.

