## Supporting information for "*DepVerdict*: using validation reports to guide model correction and refinement before deposition"

**Lamabadu Warnakulasuriya Patabendige Hiran Malinda**, **Alexander Dzierzanowski** and **Mohamad Buglisi**

Sections, figures and tables numbered with the prefix S are in this document. Other numbers refer to the main text, whose reference list carries every work cited here. Four-character codes such as 8J3A are Protein Data Bank (PDB) entry identifiers.

### S1. Settings and thresholds

In this section, every name in `code` is a module, constant or file of release 1.0.5 at commit 7714b0da404c, except where the public release is named.

#### S1.1. The threshold on $R_{free}$

A cycle's $R_{free}$, from the package's own zero-cycle *REFMAC5* run (Murshudov *et al.*, 2011), may be no more than 0.0005 above that of the run's input (`R_FREE_AGAINST_INPUT_MAX_RISE` in `depverdict/refine/cycle.py`). The rise is compared at the program's printed precision. Against the cycle's own input, the free reflections are resampled 10000 times, both models on the same indices. A rise beyond half the 95% interval width of the difference rejects the cycle, except for a standard-geometry correction, where it is recorded without deciding. The same paired comparison is made with the run's input in place of the cycle's input, with the same exception. Where the $R_{free}$ recomputed for the resampling does not match the value that *REFMAC5* prints to within 0.002, either comparison uses 0.002 as its threshold instead, which the record notes. Where either model lacks a measured $R_{free}$, the threshold is not applied, as the record states. In the public set this held for 32 of 399 kept changes, in 11 entries. In the tests it held for 17 of 306 kept changes in 3 simulated early models. It held for 1 of 118 in 1 model with planted errors.

Each of the 11 public runs recorded why its input $R_{free}$ was not measured. The causes given below for 8J3A and 9HUN come from the programs' own logs of those runs. In 2 entries (7GYL and 8PWW; 10 kept changes), the translation/libration/screw (TLS) restart model did not reproduce the deposited displacement parameters within the program's tolerance, and release 1.0.5 has no fallback measurement for that case. In 2 entries (10OT and 9P06; 11 kept changes), *REFMAC5* had no restraint dictionary for a ligand. The program had declined the dictionary generated by AceDRG, a program of the Collaborative Computational Project No. 4 (*CCP*4; Agirre *et al.*, 2023), because AceDRG's log showed that the trigger of a known AceDRG torsion defect had occurred. In 5 entries (8CD9, 9GDV, 9GIO, 9MRP and 9ND5; 9 kept changes), a covalent link joins an atom that its dictionary gives more than one hydrogen. The program's rule does not choose which of them leave. In 1 entry (8J3A; 1 kept change), AceDRG did not describe a link that needs a bond-order change at a carbonyl carbon. The public release refuses this link itself, before AceDRG runs, with the same outcome. In 1 entry (9HUN; 1 kept change), *REFMAC5* refused the link description, because the deposited model keeps hydrogens that its links remove. The first of these is a defect of release 1.0.5, corrected in the public release. The others are refusals that the program's rules, or an external program, make as written.

A cycle near the default threshold can be kept in one run and rolled back in another. Release 1.0.5 was run twice on one machine, with identical input, on each of 9 development entries, none in the test set. On 8 entries, the two runs made the same decision at every cycle. On the remaining entry, the whole-model refinement of cycle 1 raised $R_{\text{free}}$ above the run's input by 0.0005 in one run and by 0.0008 in the other. It was kept at the smaller rise and rolled back at the larger.

In the public release the threshold is a user setting, `--r-free-max-rise` on the command line and `r_free_max_rise` for the tool interface. It is accepted from 0 to 0.002, at no more than four decimals, and is written into the run record. It may be relaxed for poorly refined models. Up to 0.002, the program's comparison of two Worldwide Protein Data Bank (wwPDB) reports treats a change in $R_{\text{free}}$ as no change. A relaxed setting can keep more cycles. The cost is that the archive's recalculation can then report a larger rise. Because the threshold is measured against the run's input, it rarely decides a cycle once a whole-model refinement has been kept. An exploratory test of a development build between releases 1.0.5 and 1.1.0 ran 1 development structure and 10 of the simulated early models at 0.0005 and at 0.002, in 24 runs. The early models ran the correction loop without a validation report, so they do not stand for the full chain. The higher setting admitted 0 changes that the default refused. A rise between the two settings occurred at 1 site, on the development structure, and another criterion refused that change at both. In 7 of the 10 early models a whole-model refinement was kept first. Every later cycle with a measured $R_{\text{free}}$ then stayed at least 0.08 below the input's, so the threshold decided none of them. This test therefore neither supports nor undercuts relaxing the threshold.

#### S1.2. Policy thresholds

Table S1 lists the 16 thresholds of the program's rules, as declared in `depverdict/orchestrate/policy.py` (`THRESHOLDS`). Of them, 12 are judgments made for the package, 2 are thresholds the archive itself applies, 1 is a measurement and 1 is the precision *MolProbity* prints (Chen *et al.*, 2010). The rules have 39 branches: 17 read the model's state and 22 read one validation row.

**Table S1.** The thresholds of the program's rules. Density values are in units of the map's own σ.

| Threshold | Value | Kind |
| --- | --- | --- |
| Largest single-atom fall in $2mF_o - DF_c$ that permits an automatic move | 0.3σ | judgment |

| Threshold | Value | Kind |
| --- | --- | --- |
| Smallest gain in $2mF_o - DF_c$ a new side-chain conformation must show | 0.3σ | judgment |
| Ordered density | 1.2σ | judgment |
| Weak density | 0.6σ | judgment |
| The archive's standard-geometry outlier | $\lvert Z \rvert$ 5.0 | the archive's own |
| Ceiling at or under which a correction counts as clearing its flag | $\lvert Z \rvert$ 4.0 | judgment |
| Outlier against the monomer library | $\lvert Z \rvert$ 5.0 | judgment |
| Value inside which a corrected restraint must end | $\lvert Z \rvert$ 2.0 | judgment |
| The archive's real-space outlier | real-space R-value Z-score (RSRZ) above 2.0 | the archive's own |
| Median $B$ of a mobile segment, relative to the model median | 2.0 | judgment |
| Difference-density excursions relative to an ordered copy of the same residues | 1.5 | judgment |
| Largest fractional difference in local map standard deviation for two segments to be compared | 0.2 | judgment |
| Median fall in real-space R value delivered by a real-space torsion refit | 0.0095 | measurement, over 22 residues |
| Rise in a *MolProbity* score that is not acted on | 0.01 | the precision *MolProbity* prints |
| Distance from a modeled atom center beyond which a point counts as unmodeled | 1.2 Å | judgment |
| $mF_o - DF_c$ at an undeclared ion below which its removal is proposed | −3.0σ | judgment |

#### S1.3. Refinement, solvent and the run

Whole-model refinement by *REFMAC5* runs twice: once with automatic weighting, to read the matrix weight it reaches, and again at half that weight (`AUTO_WEIGHT_FACTOR` in `depverdict/refine/refmac.py`). *REFMAC5* reads the *CCP*4 monomer library (Agirre *et al.*, 2023). The side-chain targets of the standard amino acids are taken from the geostd library (Engh & Huber, 2006), at the smaller of the two standard deviations (`depverdict/refine/restraint_library.py`). Waters are placed only in a model under-watered for its resolution (`UNDER_WATERED_RULE` in `depverdict/refine/place_waters.py`). A run keeps at most 20 writes, counts all cycles toward a ceiling of 4 times that budget, and stops for one of 13 recorded reasons. The archive comparison reads 6 metrics (`ARCHIVE_METRICS` in `depverdict/endtoend.py`). A change in an outlier measure counts past 0.1, or at a single outlier or clash where that is smaller (`ARCHIVE_TOLERANCE_MEMBERS`). A change in an $R$ value counts past 0.002. These values (`ARCHIVE_TOLERANCE` in `depverdict/endtoend.py`) are the study's thresholds for comparing two wwPDB reports. They are *DepVerdict*'s declared tolerances, not wwPDB values, and they are distinct from the model-selection threshold of 0.0005. The registered runs used *CCP*4 9.0.015, with *REFMAC5* 5.8.0431 and the *Coot* it distributes, *Phenix* 2.2.1, *Gemmi* 0.7.5 and Python 3.13.11, the same on every machine. In every registered run that measured them, the clashscore and rotamer outliers came from the *MolProbity* programs of that *Phenix* installation.

#### S1.4. The free set in release 1.0.5

Release 1.0.5 copies the deposited free-set flags as they stand, and *REFMAC5* reads flag 0 as free unless flag 0 holds more than half the reflections. In 2 of 300 deposited reflection files (8JVF and 9CLE), the depositor's test set carries another flag value. There, *REFMAC5* took a slice of the working reflections as its free set. The program's own $R_{\text{free}}$ in those runs, and in the early model made from 9CLE, was therefore computed on reflections used in refinement, and the model-selection threshold was applied to that value. A run on the deposited test set might have kept other changes. The wwPDB reports give the outlier and harm counts of the models these runs kept, with the $R_{\text{free}}$ that the wwPDB validation service recalculates, which its reports call DCC $R_{\text{free}}$, on the deposited test set. These 3 runs kept 9 changes, and none was a whole-model refinement. In 2 further files (9GDV and 9GIO), reflections marked as working carry the test value only where no amplitude was measured. In the deposited reflection file of 9MW2, the status column and the free-flag column disagree. They name different test sets, holding 32319 and 2000 of its 80927 reflections. The deposited model's header reports 2000 free reflections. No input $R_{\text{free}}$ was measured in the run on that file, because AceDRG found no starting conformer for its ligand and wrote no restraint dictionary. In that case the public release starts AceDRG from the coordinates in the ligand's dictionary entry. It takes the test value from the deposited file and holds out every measured reflection marked free, unless the user chooses the numeric flags where the two columns disagree. Where the two columns contradict each other at measured reflections, it stops, states the header's count and asks the user which set to use.

### S2. How the entries were chosen

#### S2.1. Rules, draw and runs

The selection and analysis rules were written in `REGISTRATION.md` of the set directory `prospective_2026-12-10`, with the SHA-256 of every selection and analysis script. The file was committed (59e085756a1d) before any entry was drawn, with SHA-256 beginning 4d8fa87d7947. The draw order is the SHA-256 digest of each identifier, salted with a fixed prefix and the output value of the first pulse after that commit from the randomness beacon of the National Institute of Standards and Technology (NIST). The order therefore could not be known when the rules were fixed. The draw was committed at 47dd25035491. The data deposit gives each drawn entry's rank in that order and a SHA-256 digest of the eligible list. The draw's random inputs and the eligible list are available to referees on request.

With the public base population, either would identify entries excluded as development data. With both, the draw can be repeated.

The base population was read from the search service of the Research Collaboratory for Structural Bioinformatics PDB (RCSB PDB) at the draw. The registration and the data files name the three groups GEOMETRY (frequent geometry outliers), POOR (lower resolution or unfavorable metrics) and REPRESENTATIVE (the remaining eligible entries). Before exclusions they held 8404, 5010 and 20345 entries. Each group was taken in draw order, with a reserve of 20 entries for an entry whose input the services could not supply. No reserve was used.

Each entry ran one round of release 1.0.5, deployed from its tag, through the set's coordinator (`driver/coordinator.py`). An attempt that wrote a result is final, and only an infrastructure failure before any result earns one rerun. A rerun is an extra attempt on an entry already counted, not an extra entry. Table S2 gives how every run ended and the verdict from comparing its two wwPDB reports. The verdict reads all 6 report metrics. The harm comparison of the main text reads three of them: the clashscore, the rotamer-outlier percentage and DCC $R_{\mathrm{free}}$. Two operational events changed no registered rule. The draw stopped once at a certificate error of the RCSB PDB file server before anything was written, and was then repeated with the same random inputs. The coordinator refused the queue of the two tests because it read the queue before the queue's commit was recorded. After the commit, the refusal was removed by hand, and the same queue ran unchanged.

**Table S2.** The runs of the public set and the verdicts from comparing two wwPDB reports, by group. The verdict reads 6 metrics of the reports. Reruns are extra attempts on entries already counted.

| Runs | Frequent geometry outliers | Lower resolution or unfavorable metrics | Remaining eligible |
| --- | ---: | ---: | ---: |
| Completed | 89 | 93 | 93 |
| Completed with a recorded failure | 2 | 1 | 1 |
| Stopped or not judged | 8 | 6 | 5 |
| Not started: blocked by a deposition check before any edit | 0 | 0 | 1 |
| Failed | 1 | 0 | 0 |
| Reruns after a service failure (extra attempts) | 3 | 3 | 3 |
| Verdict: improved | 7 | 4 | 5 |
| Verdict: improved on targeted metrics only | 19 | 11 | 8 |
| Verdict: no change | 16 | 4 | 14 |
| Verdict: model unchanged | 11 | 68 | 54 |
| Verdict: mixed | 33 | 7 | 14 |

| Runs | Frequent geometry outliers | Lower resolution or unfavorable metrics | Remaining eligible |
| --- | ---: | ---: | ---: |
| Verdict: worse | 6 | 5 | 2 |
| Verdict: not judged | 8 | 1 | 3 |

### S2.2. Measures

$F = 1 - \Sigma G_{\text{after}}/\Sigma G_{\text{before}}$ over the counted entries of a group. $G_{\text{before}}$ is the number of polymer standard-geometry outliers that the run's own report on the input model lists. $G_{\text{after}}$ is the number its report on the kept model lists, carried-forward and new outliers alike. It also counts every outlier of the input report whose residue the run removed or, for a bond or angle outlier, one of whose atoms it removed, a removed conformer included. For example, take an input report listing 5 outliers and a kept model's report listing 2, one carried forward and one new. If one of the 4 outliers no longer listed was on a removed atom, $G_{\text{after}}$ is 3. An entry whose model did not change counts as no change. The interval is a percentile bootstrap over entries (10000 resamples, seed 20261208). $F$ is classed on its bounds rounded to three decimals. It is POSITIVE at or beyond $\rho$ when the lower bound is at least $\rho = 0.10$. It is POSITIVE with its size unresolved when the lower bound lies between zero and $\rho$ and the upper bound reaches $\rho$. It is UNINFORMATIVE below 15 entries or 30 listed outliers.

A changed entry is harmed when the wwPDB report on the kept model finds the clashscore, the rotamer-outlier percentage or DCC $R_{\text{free}}$ worse than on the input beyond the study's thresholds (Section S1.3). The harm guard is judged on the three groups pooled. It HOLDS when the upper bound of the Wilson 95% interval is below 0.10, FAILS when the lower bound is above it, and is UNRESOLVED otherwise. The same reading applies to each group's descriptive row. It is robust only if the class is the same with the changed entries the reports could not compare counted first as harmed and then as unharmed. In the public set, 7 of 155 compared changed models exceeded a threshold, 7 of them on DCC $R_{\text{free}}$. Counting the 10 changed models the reports could not compare as harmed gives 17 of 165 (10.3%). That is a worst-case assumption, under which the guard reads UNRESOLVED. Table S3 gives the class of every registered measure.

The fit check compares the change in per-residue real-space correlation coefficient (RSCC) at corrected residues with that at untouched residues of the same entry. Corrected residues are flagged by the report on the input with a standard-geometry outlier, moved by more than 0.02 Å and scored by both reports. Untouched residues are unflagged in both reports, keep the same atoms and moved no atom more than 0.001 Å, and at least 10 are needed. The contrast is the median over entries, with a bootstrap interval, read against $\delta = 0.010$. It reads FIT LOSS when the upper bound is below $-\delta$. When the lower bound is at least $-\delta$, it reads LOSS BELOW δ if the upper bound is below zero and NO LOSS DETECTED otherwise. Every other interval reads UNRESOLVED, and below 15 applicable entries the check is UNINFORMATIVE.

**Table S3.** The class each registered rule assigns to the results of Table 2. Intervals are 95%: bootstrap for $F$, $r$ and fit, Wilson for counts. Recovery $r$ is defined in Section S3.2, and the correction rate and its classes in Section S3.3. A dagger marks a class that changes when the changed models the reports could not compare are counted as harmed.

| Measure | Result [interval] (class) |
| --- | --- |
| $F$, frequent geometry outliers | 0.416 [0.324, 0.518] (POSITIVE, at or beyond ρ) |
| $F$, lower resolution or unfavorable metrics | 0.242 [0.118, 0.351] (POSITIVE, at or beyond ρ) |
| $F$, remaining eligible entries | 0.324 [0.183, 0.479] (POSITIVE, at or beyond ρ) |
| Fit, frequent geometry outliers | −0.014 [−0.019, −0.009] (UNRESOLVED) |
| Fit, lower resolution or unfavorable metrics | −0.022 [−0.044, −0.008] (UNINFORMATIVE, n < 15) |
| Fit, remaining eligible entries | −0.010 [−0.013, −0.005] (UNINFORMATIVE, n < 15) |
| Harm, three groups pooled | 7/155 [0.022, 0.090] (GUARD HOLDS) † |
| Harm, three groups pooled, worst case | 17/165 (UNRESOLVED) |
| Recovery $r$, simulated early models | 0.556 [0.034, 0.636] (POSITIVE, size unresolved) |
| $F$, simulated early models | 0.729 [0.594, 0.846] (POSITIVE, at or beyond ρ) |
| Harm, simulated early models | 2/47 [0.012, 0.142] (UNRESOLVED) |
| Correction rate, planted errors | 93/340 [0.229, 0.323] (CORRECTS) |
| Harm, models with planted errors | 0/42 [0.000, 0.084] (GUARD HOLDS) † |

The residues of Fig. 4 were chosen by rule, applied once per kind of correction. The rule takes the GEOMETRY entries in draw order whose fit check applies. In the first in which a kept correction of that kind names a corrected residue, it takes the first such residue in the input model's order.

### S3. How the two tests were built

#### S3.1. Selection

The entries of both tests were selected after the draw by `selection/arm_prepare.py`. They were taken from the drawn entries of GEOMETRY and REPRESENTATIVE (frequent geometry outliers and the remaining eligible entries), half from each, in draw rank, under fixed resolution and solvent rules. Early-model entries carry at least one water and are not under-watered. Each test's random seed is derived from the draw's salt, the recipe name and the identifier. The prepared inputs were committed before they were run.

#### S3.2. Simulated early models

The recipe (`selection/arm_recipes.py`) keeps model 1 and removes waters, crystallization additives other than a declared subject of investigation, hydrogens, anisotropic parameters and TLS. Every $B$ factor is set to the mean of the deposited polymer heavy atoms. A seeded smooth displacement field, a sum of plane waves of long wavelength, is scaled to a root-mean-square shift of 0.400 Å. A smooth field keeps the chain connected. Each run starts from these perturbed coordinates and uses the structure factors for the corresponding deposited model. Recovery is $r = 1 - \mathrm{RMSD}_{\mathrm{out}}/\mathrm{RMSD}_{\mathrm{in}}$, where RMSD is the root-mean-square deviation, over polymer heavy atoms matched by chain, residue, atom and alternate location, with zero for an unchanged model. The median recovery is classed against $\rho$ as $F$ is. Placed waters are matched to deposited waters within 0.5 Å over every symmetry image (`WATER_MATCH_A` in `analysis/arms_analysis.py`). Precision is the fraction of placed waters with a deposited water within that distance. Recall is the fraction of deposited waters with a placed water within it. A water may match more than one partner, so the matching is not one to one.

#### S3.3. Planted errors

In each of 50 models, two side chains were rotated by 60° and two by 120° about the Cα–Cβ bond, and one water was added in empty solvent. Where suitable residues were available, one histidine ring flip was introduced in each of 42 models and one asparagine or glutamine amide flip in each of 48 models. Candidate residues were complete, well ordered and modeled in a single conformation, with no flag in the starting report and no ligand nearby. The planted sites were well separated. A rotated side chain or a histidine flip is *corrected* when every moved atom lies within 0.5 Å of its deposited position in the final model. It is also corrected when $\chi_1$, and $\chi_2$ where the residue has one, lie within 30° of the deposited values. An amide flip is corrected when both swapped atoms lie within 0.5 Å of their deposited positions. A planted water is corrected when no water lies within 1.0 Å of the planted position. A residue absent from the final model is not corrected. A planted error is *flagged* when the report on the planted model flags its residue. The overall correction rate counts all 340 planted errors across the five kinds, flips included. Its registered interval is a Wilson 95% interval, and it is classed CORRECTS when the lower bound exceeds a threshold of 0.10. Several errors share a model, so a descriptive interval that resamples whole entries (50 entries, 10000 resamples, seed 20261208) is also given: 0.221 to 0.324, against the Wilson 0.229 to 0.323. Each test's harm guard is read as the public set's.

### S4. Data

#### S4.1. Entries excluded as development data

The exclusion list holds every entry identifier found in the development record and its files. These include a pilot, an earlier evaluation set used to build the general code, and every entry named in development work.

Of its tokens, 1075 are entries of the base population, and the draw excluded them. None of the drawn entries is among them. The list itself is not part of the public data. It is available to referees on request, and its SHA-256 is `c9ab97d9ab149ff9e6d4384ef0020cb4f7f90793b5ed0fea48a9edafe334027a`.

#### S4.2. Index of the data deposit

The files of Table S4 are written by `scripts/write_si_data.py` from the analysis outputs, with a manifest of the SHA-256 of every file and every input. Each row is one entry or one planted error, and every value is a field of the analysis outputs. The deposit also holds the wwPDB validation reports on the input and kept models and the final models. The paper's numbers are written from the same outputs by `scripts/fill_reg300.py`, `scripts/fill_p300.py` and `scripts/fill_arms300.py`, and from the run records by `scripts/fill_logs300.py` and `scripts/fill_crit300.py`. The program's counts and thresholds are read from the release's code by `tools/system_counts.py`. Its figures are drawn by `scripts/figure_one_cycle.py`, `scripts/figure1_workflow.py`, `scripts/figure_outliers300.py`, `scripts/figure5_site.py`, `scripts/figure_arms300.py` and `scripts/figure_recovery300.py`. Each has a check mode that compares its record or figure with the outputs and writes nothing. The analysis outputs begin 2fbffe13d781 (public set) and 28330f073de6 (the two tests) in SHA-256. The run outputs are fixed by the manifest commits 24016a00ebc9 and 870417369785.

**Table S4.** The per-entry data, in `supplement/data/`.

| File | One row per | Columns |
| --- | --- | --- |
| `registered_main_set.csv` | drawn entry (300) | identifier; group; draw rank; how the run ended; execution; verdict of the report comparison; whether the model changed; class of the kept corrections; kept and rolled-back writes; outliers before and after; polymer residues; status in the primary measure; harm; fit status and contrast; DCC $R_{\text{free}}$ before and its change |
| `arm_early_model.csv` | early model (50) | identifier; status; execution; verdict of the report comparison; RMSD to the deposited model before and after; recovery; DCC $R_{\text{free}}$ before, after and deposited; share of the $R_{\text{free}}$ gap recovered; clashscore before and after; waters placed, deposited and matched; harm |
| `arm_density_mismatch.csv` | planted error (340) | identifier; kind; residue; whether the report flags it; whether a decision row names it as its site; detected (flagged or so named); corrected; the entry's report-comparison verdict and harm; side chains changed elsewhere in the entry |
| `refmac_control.csv` | entry and arm | identifier; group; arm of the follow-up control (Section S5.8); whether the refinement ran; whether the displacement treatment was reproduced; RMSD to the deposited model; standard-geometry outliers; clashscore; rotamer outliers; $R_{\text{work}}$; $R_{\text{free}}$ |

| File | One row per | Columns |
| --- | --- | --- |
| `MANIFEST.json` | file | SHA-256 and row count of each file, of the withheld list and of the eligible list; SHA-256 of each input; the order rule of the draw, whose random inputs are available to referees on request |

### S5. Additional results

The numbers in this section are descriptive. They are computed from the registered outputs and the run records, except in Section S5.8, which reports new runs. None is a registered statistic.

#### S5.1. The rules on $R_{free}$

Six rules involve $R_{free}$ (Table S5). Three decide during a run, one sets the threshold of two of them where resampling cannot be used, one adds a limit for whole-model refinement, and one is used only to compare wwPDB reports after the run. Where a model's $R_{free}$ was not measured, the rules that need it do not apply, and the record says so (Section S1.1).

**Table S5.** The rules on $R_{free}$. All values come from the code of release 1.0.5.

| Rule | Purpose | Value | How the value was set | What it decides |
| --- | --- | --- | --- | --- |
| Rise against the run's input | Stops a drift built from small steps | At most 0.0005 by default, a user setting in the public release | Set below the report comparison tolerance, because the service recalculates $R_{free}$ with its own program and can report a larger rise | Every kept change |
| Paired free-set comparison with the cycle's input | Tests one cycle on its own free reflections | Half the 95% interval width of the difference, from 10000 resamples | Measured for each cycle | Rejects a cycle, except a standard-geometry correction, for which it is recorded only |
| Paired free-set comparison with the run's input | Tests the cycle's result against the run's input, which catches a drift whose single steps each pass their own comparison | Half the 95% interval width of the difference, from 10000 resamples | Measured for each cycle | Rejects a cycle even within the fixed limit above, except a standard-geometry correction, for which it is recorded only |

| Rule | Purpose | Value | How the value was set | What it decides |
| --- | --- | --- | --- | --- |
| Fallback threshold of the two paired comparisons | Gives each paired comparison a threshold where resampling cannot reproduce the program's $R_{\text{free}}$ | 0.002 | Used where the $R_{\text{free}}$ recomputed for the resampling does not match the value that *REFMAC5* prints to within 0.002. The record names the fallback | Decides in place of the interval it replaces |
| Limit on whole-model refinement | Caps what one refinement may spend | No rise beyond 0.002, and no rise at all if no validation outlier is cleared | Equal to the report comparison tolerance | A refinement cycle, with the rules above |
| Comparison of two wwPDB reports | Counts a changed model as worse | A rise in DCC $R_{\text{free}}$ beyond 0.002 | Declared before any comparison, at the service's reported precision | Nothing during a run, only the study's counts of worse models |

A correction toward a declared component, such as the stereochemistry a dictionary declares for a named ligand or the hand at the Cα of a residue, is judged differently. Its $R_{\text{free}}$ is compared with a paired twin, the cycle's input refined the same way without the correction. Its paired comparisons with the cycle's input and the run's input are recorded only. The limit of 0.0005 above the run's input still decides when comparable $R_{\text{free}}$ measurements are available for both models. No correction of this kind ran in the registered test.

#### S5.2. Per-structure outcomes and group assignment

In the group with lower resolution or unfavorable metrics, 40 of 99 counted entries listed an outlier at the start. Of these, 14 improved and 6 reached none. Among the remaining eligible entries, the figures were 31 of 98, 12 and 5. Over all three groups, the median entry with an outlier at the start lost 1. The one entry with more outliers after the run, 10 to 12, is 9VSJ, one of the two entries Fig. 4 shows.

Groups were assigned at the draw from the archived wwPDB reports, made by validation pipeline 2.49 to 2.51. The runs requested new reports on the input models, made by pipeline 2.53. Both counts exist for 299 entries. The other 1 used its public report as its baseline. They agree for 295. The counts differ for 4 entries, 4 of them among the 9 that contain nucleic acid. In 4 of the 4, every difference lies in nucleotide outliers. In the runs' own reports, 1 entry of the group with lower resolution or unfavorable metrics and 1 of the remaining eligible entries list at least 5. The registered analysis keeps the draw's grouping. If the 2 entries were moved by the runs' own reports, $F$ would be 0.416, 0.198 and 0.333, in the group order of Table 2. The range would then be 20–42%, against the registered 24–42%.

#### S5.3. Local fit at corrected residues

The fit comparison follows the registered rule. Corrected residues started from a median RSCC of 0.925, untouched residues from 0.942. Corrected residues are flagged by the report on the input with a standard-geometry outlier, moved by more than 0.02 Å and scored by both reports. Untouched residues are unflagged in both reports, keep the same atoms, and moved no atom more than 0.001 Å. In each group, the median over entries of the median change at corrected residues was −0.014, −0.022 and −0.010, in the group order of Table 2. At untouched residues it was 0.000, 0.000 and 0.000. At corrected residues, RSCC rose at 22 and was unchanged at 5, at the three decimals the reports give. Of the 165 changed models, 65 allow the comparison. In 41, a kept refinement moved nearly every residue, leaving fewer than 10 untouched. In 53, no flagged residue moved, and 6 lack a pair of reports. The comparison therefore describes local corrections, not refinement.

#### S5.4. Changed models the reports found worse

Table S6 lists the 7 changed models whose DCC $R_{\text{free}}$ rose beyond 0.002. The reports found 0 of them worse on clashscore and 0 on rotamer outliers. In 1 model, the service recalculated $R_{\text{free}}$ with a different program before and after. In 1, the program's own $R_{\text{free}}$ was not measured, so its kept changes were judged without the $R_{\text{free}}$ rules (Section S1.1). In 5 of the 6 whose run measured its own $R_{\text{free}}$, that value fell while DCC $R_{\text{free}}$ rose. On the same input model, the two values differed by up to 0.041 (7Z9B).

**Table S6.** Changed models that a wwPDB report found worse on DCC $R_{\text{free}}$. A refinement is of the whole model, and a targeted refinement refines the flagged residues and their neighbors under the report's targets. Outliers are the polymer standard-geometry outliers listed before and after the run. $R_{\text{free}}$, program, is the program's own zero-cycle value, measured on the input and then on the final model. DCC $R_{\text{free}}$ is the service's recalculation, and its program is the one the service used.

| Entry | Group | Resolution (Å) | Kept changes, by kind | Outliers before/after | $R_{\text{free}}$, program | DCC $R_{\text{free}}$ | DCC program |
|---|---|---:|---|---:|---|---|---|
| 7GPW | frequent outliers | 1.42 | 1 refinement | 5/0 | 0.2414 → 0.2375 | 0.2344 → 0.2423 | PHENIX then REFMAC |
| 7GYL | frequent outliers | 2.15 | 4 angle | 6/1 | n.a.[a] | 0.2082 → 0.2106 | REFMAC |
| 7Z9B | frequent outliers | 3.33 | 1 angle, 1 rotamer, 1 targeted refinement | 17/4 | 0.2973 → 0.2932 | 0.2565 → 0.2755 | REFMAC |
| 8B4T | frequent outliers | 1.45 | 1 bond, 1 targeted refinement | 6/1 | 0.2097 → 0.2093 | 0.2076 → 0.2170 | REFMAC |
| 8OTO | remaining | 1.80 | 1 solvent | 0/0 | 0.1797 → 0.1799 | 0.1790 → 0.1827 | PHENIX |
| 9R1I | remaining | 2.53 | 1 refinement | 0/0 | 0.2361 → 0.2297 | 0.2221 → 0.2300 | PHENIX |

| Entry | Group | Resolution (Å) | Kept changes, by kind | Outliers before/after | $R_{free}$, program | DCC $R_{free}$ | DCC program |
|---|---|---:|---|---:|---|---|---|
| 9X8B | remaining | 1.35 | 2 solvent, 1 refinement | 0/0 | 0.2128 → 0.2064 | 0.2139 → 0.2186 | REFMAC |

n.a., not available: [a]the program's own $R_{free}$ was not measured in this run (Section S1.1).

Table S7 gives, for each of the 6 metrics the report comparison reads, the number of the 155 compared changed models in which it rose, fell or did not change beyond the study's threshold. The RSRZ outliers are rescored at every residue when the service recalculates the map, so their change is not attributable to the corrected residues alone.

**Table S7.** Direction of each metric of the report comparison, over the changed models compared on all three monitored measures. DCC $R$ and DCC $R_{free}$ are the $R$ values the wwPDB service recalculates. Lower is better for every metric. A change counts only beyond the study's threshold for that metric (Section S1.3).

| Metric | Rose | Fell | Unchanged |
|---|---:|---:|---:|
| Clashscore | 0 | 93 | 62 |
| Rotamer outliers (%) | 0 | 46 | 109 |
| Ramachandran outliers (%) | 11 | 9 | 135 |
| RSRZ outliers (%) | 51 | 35 | 69 |
| DCC $R$ | 31 | 19 | 105 |
| DCC $R_{free}$ | 7 | 30 | 118 |

#### S5.5. Planted flips and waters

The program acted at 24 of the 48 planted amide flips, with bond-length corrections and contact proposals. Bond-length corrections were kept at 15 sites and rolled back in 7 cycles, and 2 contact proposals wrote nothing. Of the 42 planted histidine flips, 0 were acted on. Over the 50 runs, 0 decision-log rows proposed a flip, and 0 runs listed a flip among their questions for the user. A planted water counts as corrected when no water lies within 1.0 Å of its site. For each such site, the nearest water of the final model was found over symmetry images, within 4.0 Å. The 4 corrections at sites the report did not flag were all planted waters: in 2 the water was gone, and in 2 it had moved more than 1.0 Å.

#### S5.6. A decision record

Table S8 shows two cycles from the decision log of 9H8W, the entry of the planarity correction in Fig. 4. It was chosen by a fixed rule: the first entry of the frequent-outlier group, in draw order, whose log holds both a kept and a rolled-back cycle. The cycles shown are its first rolled-back and its first kept cycle. The log holds 24 cycles: 3 kept, 13 rolled back, 1 declined on the evidence and 7 that wrote nothing. After a rolled-back cycle, the next cycle starts from the model before it.

**Table S8.** Two cycles of one public entry's decision log. Values are the program's own measurements of the cycle's input and of its result. Rotamer outliers are a percentage.

| Cycle | Correction | Site | Clashscore | Rotamer outliers | $R_{free}$ | Rule applied | Outcome |
| --- | --- | --- | --- | --- | --- | --- | --- |
| 1 | whole-model refinement | whole model | 1.65 → 1.84 | 3.10 → 2.59 | 0.2741 → 0.2738 | Clashscore may rise by at most 0.01 | Rolled back on clashscore |
| 14 | planarity correction | Arg A29 | 1.65 → 1.65 | 3.10 → 3.10 | 0.2741 → 0.2743 | $R_{free}$ at most 0.0005 above the run's input | Kept |

#### S5.7. Run time and hardware

Run time is the wall-clock time of all of a run's tasks, from the coordinator's records. It covers the 299 runs that started. The remaining 1 was stopped by its deposition checks before any edit. It includes every attempt, among them the reruns after a service failure (Table S2). It also includes each report requested from the wwPDB validation service, each later poll for one, and the load of the other runs on the same machine. The median was 11.3 min, with a range of 2.6 to 106.8 min. Over the 297 runs that wrote a decision log, the correction cycles took a median of 3.2 min and at most 92.6 min. A workstation with 16 logical processors and 62 GB of memory ran 258 of these runs, at most 5 at a time. One with 20 logical processors and 46 GB ran 41, at most 1 at a time.

#### S5.8. Follow-up control: refinement without the program's decisions

This control was run after the registered test and is not part of it. Table S9 gives its results. It used the 50 simulated early models and the 100 entries of the frequent-outlier group. Three *REFMAC5* refinements of 10 cycles started from the registered run's own input model, reflections, free set and ligand dictionary. All ran through the refinement function of release 1.0.5, and every refined model was kept.

The first used the automatic weight and *CCP4*'s monomer library. The second halved the automatic weight and held ligands in place. The third also took *DepVerdict*'s restraint library. This follows geostd for side-chain targets, tightens some standard deviations, backbone ones included, and holds the arginine group to one plane. The third is the refinement *DepVerdict* itself proposes. Each halved weight is half of what that refinement reached on its own. In 13 entries with a covalent link the weight stayed automatic, as it does in *DepVerdict*.

Outliers are counted by *DepVerdict*'s own local count, because no model was sent to the service. The count follows the listing rules seen in wwPDB reports, covers the standard amino acids only and lists slightly more outliers than the reports. *DepVerdict* also uses it to accept or refuse a refinement. The clashscore and rotamer outliers come mostly from CCP4's copy of *MolProbity*.

The scoring rules were fixed before the full run and said that a failed refinement would not be repeated. After the first results were read, that rule was changed. The 11 entries that had failed for reasons of setup, of file format or of the release's own checks were run again, and 10 then ran. For recovery, this could only favor refinement. For geometry, it favored *DepVerdict*: $F$ of the first refinement fell from 0.187 to 0.090. In 4 early models and 9 public entries no refinement finished. Six had no restraint dictionary. In the other seven, release 1.0.5 or *refmacat* stopped at a covalent link, and *REFMAC5* alone was not tried. A failed early model counts as zero recovery. The definition of the polymer was also corrected after the results, which changed no count by more than one outlier. In 35 public entries refinement replaced anisotropic displacement parameters by isotropic ones, which *DepVerdict* refuses to do.

**Table S9.** Refinement without decisions, against *DepVerdict*. Recovery is the median of Section S3.2. $F$ is the fraction of outliers removed, with its 95% interval. A model is worse when its clashscore, rotamer-outlier percentage or $R_{free}$ rose beyond the study's thresholds (Section S1.3). These are local measurements. The wwPDB reports found more *DepVerdict* models worse (Table 2). The two rows split by *DepVerdict*'s decision were added after the results were read. The last two rows leave out the entries whose displacement parameters were replaced. n.a., not applicable: recovery, $F$ and models worse are measured against the input.

| Measure (models) | Input | Automatic weight, *CCP*4 library | Half weight, *CCP*4 library | Half weight, *DepVerdict* targets | *DepVerdict* |
| --- | --- | --- | --- | --- | --- |
| Early models: recovery (50) | n.a. | 0.62 [0.58, 0.67] | 0.62 [0.58, 0.66] | 0.63 [0.59, 0.66] | 0.56 [0.03, 0.64] |
| Recovery where *DepVerdict* kept a refinement (30) | n.a. | 0.66 | 0.66 | 0.66 | 0.66 |
| Recovery where it kept none (20) | n.a. | 0.58 | 0.57 | 0.57 | 0.01 |
| Outliers (46) | 13084 | 492 | 255 | 54 | 2834 |
| Models worse (46) | n.a. | 26 | 16 | 16 | 0 |
| Public entries: outliers (91) | 1711 | 1557 | 685 | 84 | 962 |
| $F$ | n.a. | 0.090 [−0.170, 0.294] | 0.600 [0.493, 0.684] | 0.951 [0.932, 0.967] | 0.438 [0.335, 0.545] |
| Median $R_{free}$ (88) | 0.244 | 0.245 | 0.245 | 0.245 | 0.243 |
| Models worse (87) | n.a. | 67 | 46 | 50 | 1 |
| Displacement kept: outliers (56) | 1018 | 998 | 441 | 51 | 333 |

| Measure (models) | Input | Automatic weight, *CCP*4 library | Half weight, *CCP*4 library | Half weight, *DepVerdict* targets | *DepVerdict* |
| --- | --- | --- | --- | --- | --- |
| Displacement kept: models worse (55) | n.a. | 35 | 19 | 24 | 1 |

The first refinement is *REFMAC5* without the report as a guide. It was compared with *DepVerdict* entry by entry on outliers, clashscore, rotamer outliers and $R_{\text{free}}$, a count added after the results were read. One led an entry when it was better on at least one measure and worse on none. Of 87 public entries *DepVerdict* led 35 and *REFMAC5* 0, 51 were mixed and 1 was the same. Where the displacement parameters were kept, the counts were 29, 0, 25 and 1 of 55. The last is 8B4T, where no measure differed beyond the thresholds. Of 46 early models *DepVerdict* led 19, *REFMAC5* 1, and 26 were mixed. By single measure, *DepVerdict* was better in 60, 53, 50 and 36 public entries and *REFMAC5* in 21, 27, 25 and 11, in that order.

Recovery came from refinement. Where *DepVerdict* kept a whole-model refinement, all four columns recovered about the same. Where it kept none, the third refinement recovered 0.57 and *DepVerdict* 0.01. The median paired difference between them over all 50 models was 0.000 (95% interval 0.000 to 0.000), because they agree in many models. The mean was 0.18. *DepVerdict*'s thresholds therefore cost recovery. All 16 early models that the third refinement left worse on a monitored measure still ended closer to the deposited model, with a median recovery of 0.59.

Both parts of *DepVerdict*'s refinement settings lowered the outlier count of the public entries. Halving the weight and holding ligands raised $F$ by 0.510 (95% interval 0.380 to 0.678). *DepVerdict*'s targets raised it by a further 0.351 (95% interval 0.276 to 0.446). That second gain follows largely from the design, because the count judges side chains by the same targets. *DepVerdict* itself removed fewer outliers than the third refinement. It removed more than the first in the public entries, by 0.348 (95% interval 0.097 to 0.639), and fewer in the early models. In the 35 entries whose displacement parameters were replaced, the two did not separate. It keeps a refinement only when the monitored measures stay within its thresholds (Table S5), so the low number of its models that end worse also follows from its rules.
